# Triplet loss metric learning re-identifies the origin of soil samples from reference-free metagenomic features

**DOI:** 10.64898/2026.12.15.774152

**Authors:** Michał B. Kowalski, Kamila Marszałek, Alina Frolova, Agata Jagiełło, Anna Woźniak, Maria Szargut, Błażej Szczerba, Kaja Milanowska-Zabel, Rafał Płoski, Renata Zbieć-Piekarska, Andrzej Ossowski, Wojciech Branicki, Paweł P. Łabaj

## Abstract

Linking a soil trace to its place of origin is a recurring forensic question, but taxonomic profiling ties the geographic signal to what reference databases contain and can name, which makes the profiles prone to sparsity, assignment errors and taxonomic inflation (redundancy). We reframed soil provenance as a re-identification problem and applied triplet loss metric learning, developed originally for face recognition, to 947 whole metagenome soil samples from 80 collection points across 12 urban areas in Poland. Samples were described by 1015 reference-free features derived from differential assembly of per-site de Bruijn graphs and all-relevant feature selection. A semi-hard triplet loss network compressed these into 200 normalized embedding dimensions, and a dense classifier with sigmoid outputs returned an independent probability for each site. Training and evaluation used an 80/20 split stratified by season and collection point, with feature discovery performed on three sampling seasons out of four. The system reached a weighted F1 score of 0.94, label ranking average precision of 0.95, balanced accuracy of 0.94 and coverage error of 1.50. Embeddings generalized to targeted panel data the networks had never seen. Classified after the fact against GTDB R226 (Genome Taxonomy Database release 226), 90.1% of the panel features were placed in a lineage but only 20.5% carried a named genus. On independent mock casework, calibrated thresholds gave 88% sensitivity at a 0% false-positive rate, showing that geographic identity persists across seasons and survives deposition on evidence.

## Introduction

Soil is among the most frequently encountered forms of trace evidence, and the question asked in casework is almost always the same: where did this material come from? Classical forensic soil examination adresses this question through physical and chemical description - colour, mineralogy, particle size, elemental composition - yet these methods lose discriminating power exactly where investigations need it most, in geologically homogeneous terrain and when only milligrams of material are recovered (Allwood et al., 2020; Fitzpatrick and Donnelly, 2021). Soil microbial communities offer a different and potentially more informative signal. A gram of soil contains an enormous and highly site-specific assemblage of organisms (Trevors, 2010). Geographic location and ecological niches shape this composition more strongly than soil type itself (Habtom et al., 2017) and the community varies over distances far shorter than those relied upon by classical methods based on geological features. The existence of such signal at a useful resolution has been established through large-scale sequencing. The MetaSUB International Consortium sampled mass transit systems and urban surfaces around the world, producing a global atlas of almost five thousand samples from sixty urban areas. The atlas showed taxonomic specificity between urban areas and between districts of the same urban area, while urban areas with similar climate sometimes resembling one another more than their neighbours (Afshinnekoo et al., 2015; Danko et al., 2021). The data has been undergoing community benchmarking through successive CAMDA challenges: the MetaSUB Forensics Challenges of 2018 and 2019, the Metagenomic Geolocation Challenge of 2020, and the antimicrobial resistance forensics challenges that followed (Kreil et al., 2021). The conclusions drawn across those rounds shaped the present work directly, as the taxonomic features proved biased, sparse, incomplete, and performed poorly on blinded samples; reference databases were judged too sparse and noisy to carry the task; samples from similar climates were persistently confused; and the curse of dimensionality limited what feature selection could recover (Casimiro-Soriguer et al., 2019; Ryan, 2019; Zhu et al., 2019). What proved effective was signal at the oligonucleotide level: unique k-mer signatures distinguished urban areas whose metadata were otherwise alike (Kawulok and Deorowicz, 2015; Kawulok et al., 2019).

The current state of the art in microbiome geolocation is mGPS, the microbiome Geographic Population Structure tool (Zhang et al., 2024). Trained on 4135 urban transit samples from 53 urban areas, 237 soil samples from 18 countries and 131 marine samples from nine water bodies, mGPS predicted the source urban area for 92% of urban samples and the within-area source for 82%, resolving transit stations only a few hundred metres apart. It assigned soil and marine sampling sites for 86% and 74% of samples respectively. Together with surveys of the wider field (Robinson et al., 2021; Oliveira et al., 2024), it establishes that fine-scale geographic assignment is both achievable and forensically relevant. It also inherits a structural constraint shared by nearly all such work: it relies on the relative abundances of taxa that reference databases can identify, and therefore only on the fraction of the community that can be named. Reference-based profiling discards the uncultured majority of soil organisms, which dominate terrestrial microbiomes (Fierer, 2017; Lloyd et al., 2018), and the taxonomic resolution available from marker-gene approaches is coarse as 16S rRNA profiling has been shown to support differentiation only between continents (Walker and Datta, 2019). The markers most useful for distinguishing one Polish urban area from another are, by construction, unlikely to belong to well-characterised species. In the testing panel developed within the present project, MegaBLAST (Zhang et al., 2000; Morgulis et al., 2008) against the full NCBI RefSeq Nucleotide database (O’Leary et al., 2016) classified only 47.5% of selected markers, leaving the majority unassigned (Marszałek et al., 2026). A method restricted to named taxa cannot use that half of the signal. Reference-free representations built directly from sequence - de Bruijn graphs over k-mers, indexed and queried at scale by frameworks such as the MetaGraph (Karasikov et al., 2025) remove the restriction, at the cost of producing features with no biological label (but instead the label can be assigned to sampling site metadata).

The Soil Microbiome Analysis Forensic Tool (SMAFT) project was designed around that trade-off. Its test area, Poland, represents a difficult case: compact, largely flat, with low climatic and microclimatic differentiation, so that any discrimination achieved would not be an artefact of strong environmental gradients. Twelve collection areas and eighty collection points were selected from twenty years of climatic, meteorological and geographic data, and sampled in triplicate across four seasons (Marszałek et al., 2026). A full metagenomic characterisation of a dataset of this depth remains an ongoing effort and lies outside the scope of the present study; taxonomy is assigned here only to the selected panel features. The reference-free backbone of SMAFT was discovered by deep Whole Metagenome Sequencing (WMS), from which informative sequences were extracted by differential assembly of per-site de Bruijn graphs. Casework deployment was then made economically feasible by a targeted panel, with hybridisation capture using Roche KAPA HyperPlus the most accurate enrichment chemistry, reaching an F1 score of 0.94 from 5 ng of input DNA (Marszałek et al., 2026). What remained was the inference layer, where the shape of the curated dataset — far more features than samples, spread thinly across eighty classes — favours learning a metric over learning decision boundaries.

Here we describe the machine learning system built on that principle: a semi-hard triplet loss network that compresses 1015 reference-free metagenomic features (that the targeted sequencing panel is based on) into 200 embedding dimensions, followed by a dense classifier returning an independent probability of origin for each of eighty collection points (Fig. 1). We evaluate it on a held-out test set stratified by season and collection point, test transfer to targeted panel data the networks had never seen, and calibrate operating thresholds on mock casework in which soil was deposited on footwear and clothing and stored under three regimes for up to three months. In doing so we examine whether a geographic signal discovered from three sampling seasons remains recoverable across the full annual cycle, a question left open in the technology testing study (Marszałek et al., 2026).

**Figure 1.**
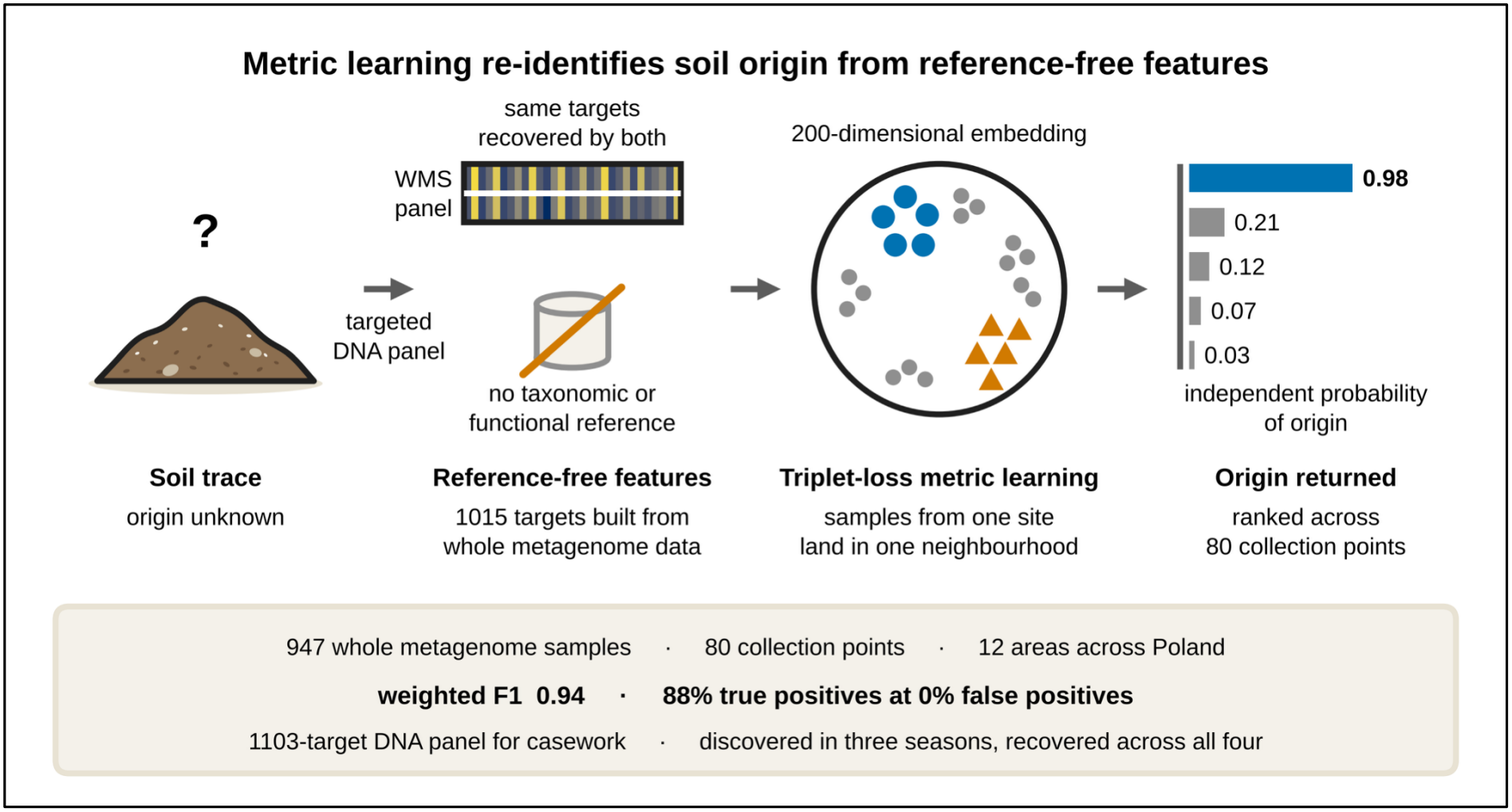
Reference-free re-identification of soil origin by triplet loss metric learning. A soil trace of unknown origin is sequenced on the targeted DNA panel, whose targets were built from whole metagenome data and are recovered by both sequencing approaches. A semi-hard triplet loss network compresses the 1015 reference-free features into a 200-dimensional embedding, in which samples from one collection point lie together, and a dense classifier returns an independent probability of origin for each of the 80 collection points. Blue circles and orange triangles mark two example collection points, and grey dots the remaining ones. The system uses no taxonomic or functional reference database. The heatmap, point positions and probabilities are schematic and do not represent data. The full pipeline is shown in Figure 2.

## Methods

### Samples, sequencing and read pre-processing

Soil was collected from twelve urban areas comprising eighty collection points across Poland, selected from twenty years of climatic, meteorological and geographic data, and sampled in triplicate across four seasons. Sampling design, collection protocol, DNA extraction with the DNeasy PowerSoil Pro kit (Qiagen) from 250 mg of soil, and spike-in control addition (ZymoBIOMICS D6320) are described in full in Marszałek et al. 2026. Whole metagenome sequencing was performed on an Illumina NovaSeq 6000 using the S4 Reagent Kit v1.5 300-cycles, to a design threshold of at least 100 million read pairs (2 × 150 bp, approximately 30 Gbp) per sample, preceded by shallow technical sequencing on an Illumina MiSeq FGx. Raw data were demultiplexed with bcl2fastq (v2.20.0.422) (bcl2fastq2 Conversion Software v2.20 Software Guide (15051736), n.d.) with no tolerance for index errors.

Reads were pre-processed with fastp (v0.20.0) (Chen et al., 2018) and quality metrics aggregated with MultiQC (v1.8) (Ewels et al., 2016). Only samples passing quality checkpoints advanced to analysis, yielding 947 quality-filtered samples from the 960 planned.

### Reference-free feature extraction

Metagenomic features were derived without reference to taxonomic or functional databases, using the MetaGraph framework (v0.1.0b) (Karasikov et al., 2025) with k = 31, the value recommended by the framework authors. For each main sampling site, a de Bruijn graph was constructed from the reads of every collection point belonging to that site, using data from three sampling seasons; the fourth season was delayed by pandemic restrictions and was not available at the feature extraction stage. Each graph was cleaned of redundancy by tip pruning, and the resulting unitigs were exported to per-site FASTA files. Graphs were then rebuilt and annotated with source filenames and associated metadata. Finally, differential assembly was performed under rules that excluded any sequence with similarity above 30% to the MetaSUB Global Metagenomic Atlas (Danko et al., 2021), retaining only sequences specific to Polish soil. This produced approximately 20 million candidate metagenomic features with lengths from 150 bp to 10000 bp.

### Quantification, normalization and pre-filtering

Candidate features were used as a FASTA reference against which the original FASTQ reads were mapped, using the k-mer pseudoalignment quantifier kallisto (v 0.46.0) (Bray et al., 2016). Within-sample normalisation used Transcripts Per Million, chosen because it avoids bias by oligonucleotide length - material for targets of variable length derived from metagenomes. Across-sample normalisation used standardisation by mean and standard deviation, chosen as the least elaborate transformation adequate to data already transformed within samples. After length filtering and abundance filtering (up to 6500bp of length and presence in at least half of samples) stratified by sampling point, 8034961 engineered features remained for selection across 947 observations.

### Feature selection

Feature selection proceeded in two stages. First, an Extra Trees Classifier (Pedregosa et al., 2011; 3.2.4.3.3. sklearn.ensemble.ExtraTreesClassifier — scikit-learn 0.22.2 documentation, n.d.) with the entropy criterion was trained on all 8034961 features, and feature importance scores used to identify those with the highest cohort-differentiating variability for a given main sampling site. Importance scores ranged from 0 to above 2.0 × 10^-4^; inspection of the score distribution set a threshold of ≥ 5.0 × 10^-5^, reducing the set to 2397 informative features.

Second, the Boruta (Kursa and Rudnicki, 2010) all-relevant feature selection algorithm was applied to those 2397 features, implemented as the scikit-learn-contrib module BorutaPy. Boruta (scikit-learn-contrib/boruta_py, 2026) generates shadow features carrying no intended information gain, compares original against shadow features over iterative random forest trainings, and assigns relevance by inspecting the tails of a binomial distribution. This identified 1015 all-relevant features of length 150bp to 6500bp, which constitute the quantitative input to the system described below. The curated set therefore comprises 1015 variables measured on 947 samples distributed over eighty collection points, approximately twelve samples per point. The two-stage feature selection system is summarized in Fig. 2, produced with matplotlib (v3.0.0) (Hunter, 2007; Caswell et al., 2018), seaborn (v0.9.0) (Waskom et al., 2018; Waskom, 2021) and Canva.

**Figure 2.**
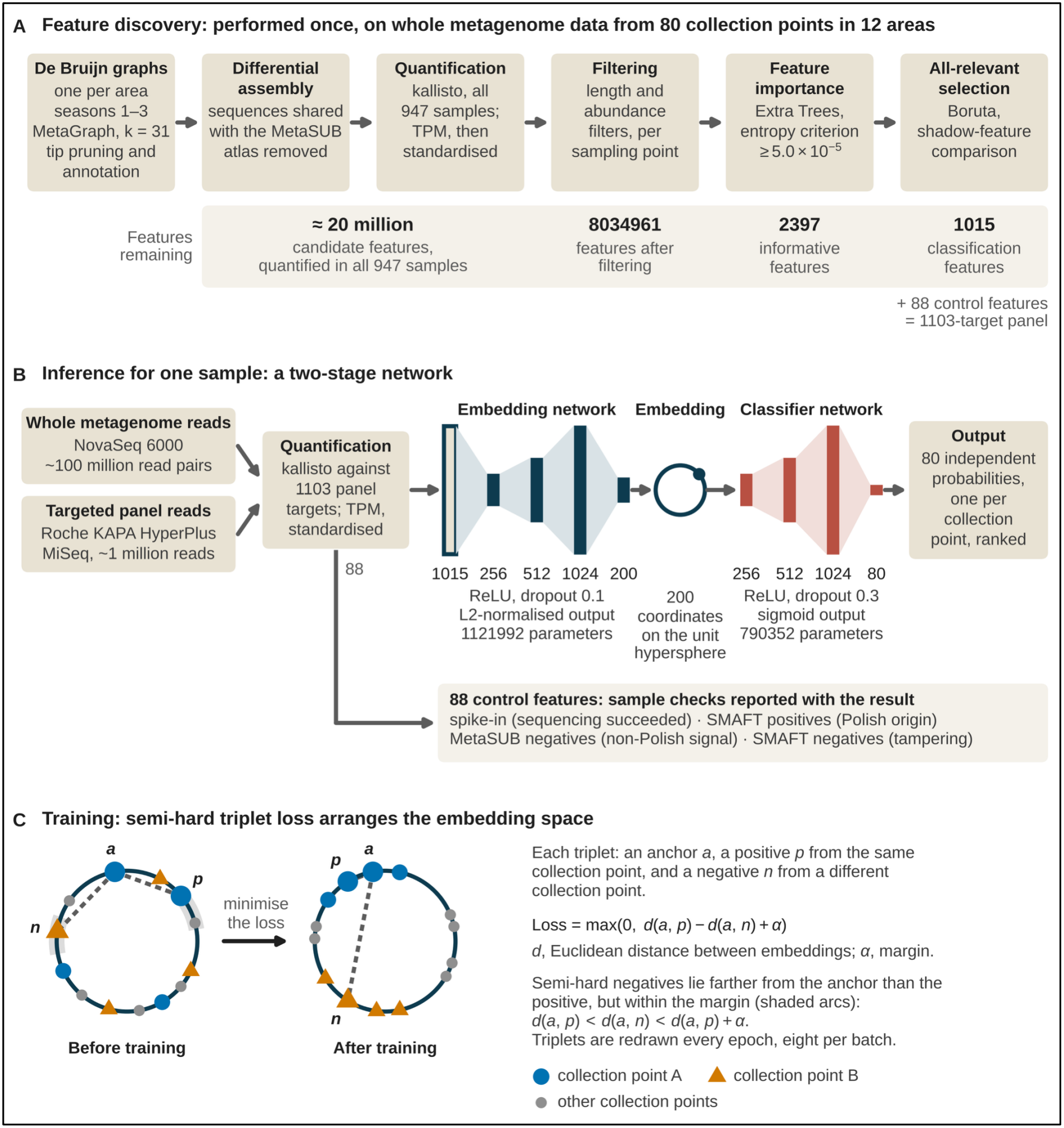
Overview of the reference-free system for re-identifying the origin of soil samples. (a) Feature discovery, performed once on whole metagenome sequencing data. Reads from sampling seasons 1 - 3 were assembled into one de Bruijn graph per collection area (MetaGraph, k = 31), and differential assembly removed sequences shared with the MetaSUB atlas, leaving approximately 20 million candidate features. These were quantified with kallisto in all 947 samples, and filtering on length and abundance within each sampling point retained 8034961 features. Feature-importance ranking (Extra Trees, entropy criterion, importance ≥ 5.0 × 10⁻⁵) reduced these to 2397 informative features, and all-relevant selection (Boruta) retained 1015 classification features, which together with 88 control features form the 1103-target sequencing panel. The band gives the number of features remaining after each step. (b) Inference for a single sample. Reads from whole metagenome or targeted panel sequencing are quantified against the panel targets. The 1015 classification features pass through the embedding network, whose output is L2-normalised onto the unit hypersphere in 200 dimensions, and then through the classifier network, which returns an independent sigmoid probability for each of the 80 collection points. Bar heights are proportional to layer width. The 88 control features are evaluated separately as sample checks and do not enter either network. (c) Training principle. The embedding network is trained on triplets of an anchor (a), a positive (p) from the same collection point, shown in blue, and a negative (n) from a different collection point, shown in orange, using a semi-hard triplet loss that pulls same-site samples together and pushes different-site samples beyond the margin α. Grey arcs mark the semi-hard region, d(a, p) < d(a, n) < d(a, p) + α. Circles are a two-dimensional schematic of the 200-dimensional hypersphere; point positions are illustrative and do not represent data.

### Taxonomic classification of the panel

The 1015 classification features and, for comparison, the 200 sequences of the technology testing panel (Marszałek et al., 2026) were assigned taxonomy with the easy-taxonomy workflow of MMseqs2 (version 18.8cc5c) (Mirdita et al., 2019, 2021) against the Genome Taxonomy Database, release 226 (GTDB R226) (Parks et al., 2022; Parks and Hugenholtz, n.d.). The reference comprised the protein sequences of the R226 species-representative genomes (437238178 proteins from 143614 bacterial and archaeal genomes), each inheriting the GTDB lineage of its genome. GTDB R226 was used for consistency with the classification of the study’s metagenome-assembled genomes (Ewels et al., 2020; Krakau et al., 2022; Yates et al., 2026a) and taxonomic profiling of the dataset (Ewels et al., 2020; Stamouli et al., 2023; Yates et al., 2026b). The search was translated: open reading frames of at least 30 codons were extracted from all six frames of each sequence, without requiring a start codon and retaining frames truncated at sequence ends, and searched against the GTDB proteins with the workflow’s default parameters. Each open reading frame received the lowest common ancestor of its best hit and of all candidates scoring at least as well over the same aligned region (approximate 2bLCA) (Mirdita et al., 2021). Each sequence then received the most specific taxon supported by a majority of its open-reading-frame votes, weighted by −log(E-value) (majority threshold 0.5). A sequence was counted as assigned at a rank when its label lay at that rank or below, and as unclassified when it had no hit or its lowest common ancestor fell at the root of the taxonomy; no assignment was removed after classification. Because the rank of a label does not scale with sequence identity, genus- and species-rank labels denote the nearest GTDB relative, not an identification. Outputs were summarised and plotted in Python (v3.13.9) (Van Rossum and Drake, 2009; The Python Language Reference, n.d.) with pandas (v2.3.3) (McKinney, 2010; The pandas development team, 2025) and Plotly (v6.5.2) (Kruchten et al., 2025).

### Qualitative control features

Alongside the quantitative classification features, 88 qualitative features were engineered by frequency of occurrence to act as sanity checks on each tested sample, in four categories: spike-in features, confirming that the sample was sequenced correctly; SMAFT positives, highly frequent Polish environmental features confirming Polish origin; MetaSUB negatives, universally occurring features from the MetaSUB collection, flagging signal from outside Poland; and SMAFT negatives, very rare Polish environmental features whose presence would indicate that a sample had been tampered with. The 88 qualitative markers were selected by hand using descriptive statistics over their occurrence across the entire SMAFT dataset. Together with the 1015 classification features they form the 1103-feature hybrid SMAFT targeted sequencing panel.

### Embedding network

The first part of the SMAFT system learns a metric rather than a decision boundary. Rather than partitioning the feature space among eighty classes, a triplet-loss network (the metric learning architecture introduced with FaceNet (Schroff et al., 2015) for recognising many identities from few images each) learns an embedding in which samples sharing an origin lie close together and samples from different origins lie apart. A feedforward network was trained with the TensorFlow (v2.4.1) (Abadi et al., 2015) semi-hard triplet loss (TensorFlow Addons Losses: TripletSemiHardLoss, n.d.), a less constrained formulation of the triplet loss in which the negative example is selected to be further from the anchor than the positive but still within the margin. The architecture is an inverted funnel: dense layers of 256, 512 and 1024 units with ReLU activation, each followed by dropout at rate 0.1, then a final dense layer of 200 units with no activation whose output is L2-normalised, so that the network emits coordinates in a 200-dimensional Euclidean space on the unit hypersphere. Embeddings were regularized by the L2 (ridge) penalty, chosen for gradual and smooth optimization given that feature relevance had already been established at the selection stage. The network has 1121992 trainable parameters, reducing dimensionality from 1015 features to 200 embedding coordinates.

Training data were supplied by a generator implemented as a Keras (Chollet and others, 2015) Sequence object. For each item the generator draws an anchor at random without replacement from the remaining indices, draws a positive example at random from the same class, and draws a negative example at random from all other classes, emitting triplets in batches of eight (24 rows per batch) and resetting its index pool at the end of each epoch. Supplying triplets this way, rather than from a fixed enumeration, exposes the network to new permutations of samples at every epoch and prevents leakage between the anchor and its paired examples. The random seed was fixed for reproducibility. Training ran for up to 500 epochs with learning rate reduction on plateau and early stopping; the retained model stopped at 300 epochs.

### Classifier network

The second part of SMAFT system assigns origin from the learned embedding. It takes the 200 embedding coordinates as input and passes them through dense layers of 256, 512 and 1024 units with ReLU activation, each followed by dropout at rate 0.3, to a final layer of 80 units. The network has approximately 790352 trainable parameters. The higher dropout rate relative to the embedding network addresses the main design constraint at this stage: the classifier must remain sensitive to small shifts in metagenomic profile without overfitting to them.

The output layer uses a sigmoid rather than a softmax activation. This is a deliberate departure from standard multi-class practice and follows from the forensic application. A softmax returns a vector of probabilities summing to one, forcing the sample into the set of known classes; a sigmoid returns an independent probability between 0 and 1 for each of the eighty collection points. The examiner therefore receives a ranked set of calibrated per-site probabilities rather than a compulsory single assignment, which is the form of output a forensic expert can act on and threshold. The summary of the developed networks is presented in Fig. 2. Training ran for up to 200 epochs with learning rate reduction on plateau and early stopping; the retained model stopped at 100 epochs.

### Evaluation design

The dataset was divided into training and test partitions in an 80/20 ratio by stratified random sampling, with strata defined jointly by sampling season and collection point, so that both partitions preserve the distribution of seasons and of sites present in the full dataset. The test partition was consequently not blind with respect to either variable: samples from the same collection point and the same season occur in both partitions. The evaluation therefore measures the system’s ability to recognise a site from a profile of a kind it has seen that site produces, rather than its ability to extrapolate to an unsampled time of year. Feature extraction preceded the split and used data from three sampling seasons only.

Conventional k-fold cross-validation was not applied, because the triplet generator resamples the training partition into new permutations of anchor, positive and negative examples at every epoch.

Two further evaluations are independent of this split. Transfer to targeted panel data used samples produced by a different enrichment chemistry on a different instrument, which neither network had encountered in any form. The mock casework evaluation used physically distinct material prepared after model development. Both therefore assess generalisation to data unrepresented in the training partition.

The geometry of the learned embedding was inspected by t-SNE (t-distributed stochastic neighbor embedding) projection over the full dataset, to confirm that samples from the same collection point cluster together irrespective of the season in which they were collected.

### Mock casework and threshold calibration

To establish how microbial profiles behave on trace evidence rather than on freshly collected soil, three soil samples from different collection areas were applied to worn and to new footwear soles and to worn and new denim trousers (Fig. 3). Footwear was selected for tread patterns in which soil microaggregates accumulate; denim was included because its dyes are known to inhibit DNA polymerase and may therefore affect recovered profiles (Larkin and Harbison, 1999; El-Shorbagy et al., 2022). Materials were cut into sections and stored under three regimes: cold room at 4 °C, room temperature at 21 °C and incubation chamber (plant growth chamber with regulated temperature and humidity) at 30 °C. Sampling followed a time series beginning on the day of application and continuing after one week, one month and three months. DNA was extracted as above, libraries prepared with the Roche KAPA HyperPlus kit against the SMAFT panel, and sequencing performed on an Illumina MiSeq using the v2 300 cycles reagent kit (Marszałek et al., 2026).

**Figure 3.**
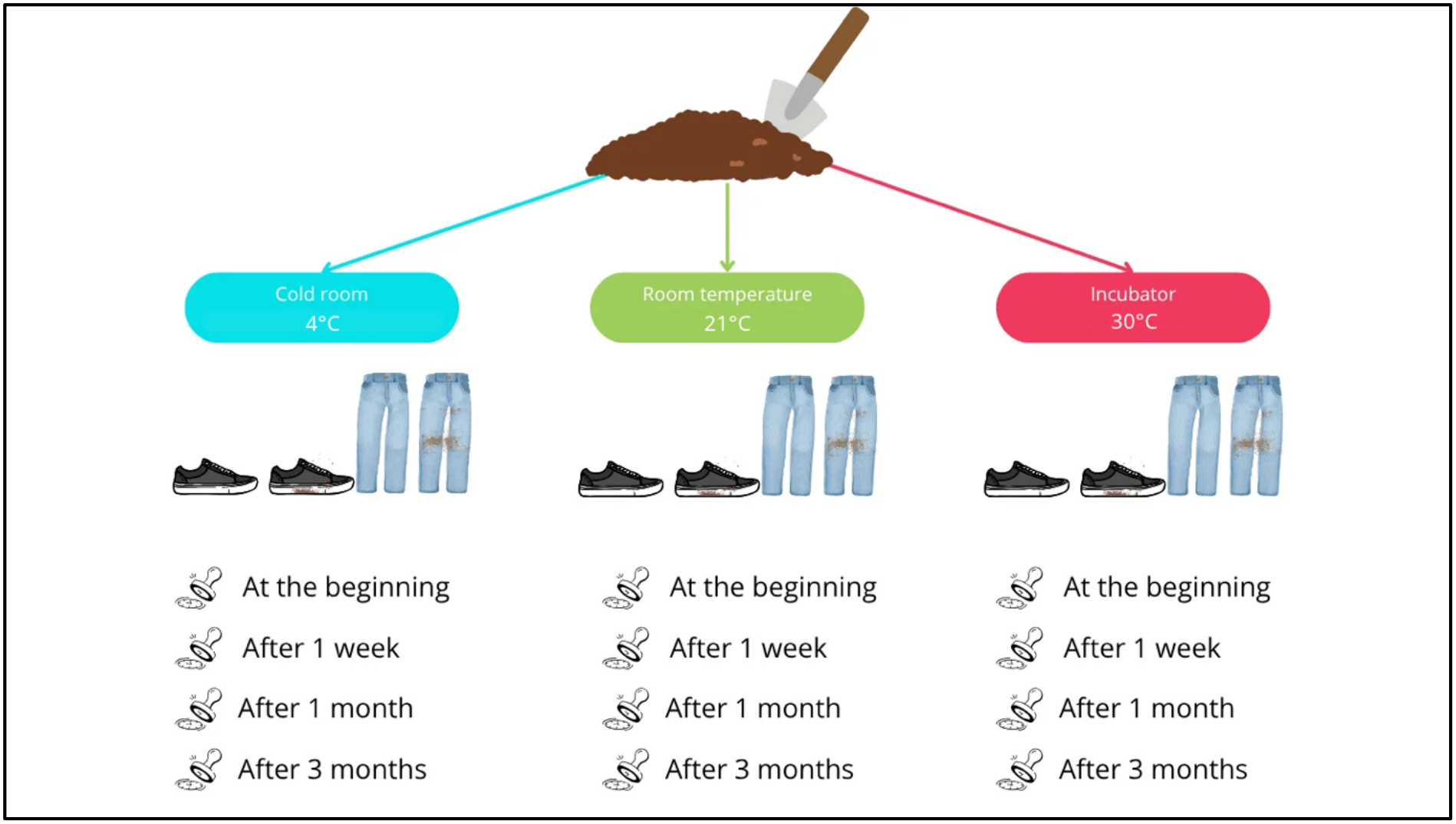
Design of the mock casework experiment. Soil from three randomly selected collection areas was applied to four carriers — clean and previously worn shoe soles, and clean and previously worn jeans — and each set was stored under one of three regimes: a cold room at 4 °C, ambient laboratory conditions at 21 °C, and an incubation chamberplant growth chamber at 30 °C. Footwear was chosen for tread patterns in which soil microaggregates accumulate, and jeans because indigo dyes inhibit DNA polymerase. Carriers described as worn had been in normal use for 48 hours before the test soil was applied, so that they already carried a microbiome of their own. Material was recovered from each carrier and sequenced on the targeted panel at four times: on the day of application, after one week, after one month and after three months. The day-of-application samples are not included in the analysis, which covers the three later time points and 324 samples in total.

Inference was run on each group and F1 score and balanced categorical accuracy computed per storage condition and time point. Probability thresholds were derived per sample type, storage condition and time point from the occurrence of the first false positive result, and the resulting distributions presented to forensic practitioners for a decision on which conditions should govern calibration for operational use.

### Compute environment and implementation

The MetaGraph stage was the dominant computational cost, requiring approximately 2000 CPU cores and 4 TB of RAM on the Athena supercomputer at ACK Cyfronet AGH, part of the PLGrid infrastructure; differential assembly of unique contigs required comparable resources. Feature importance analysis and all-relevant feature selection used 200 CPU cores and 2 TB of RAM. Following feature selection, the computational requirement fell to 12 CPU cores and a single GPU; networks were trained on an NVIDIA Tesla V100. The production system was implemented by Ardigen partner using Nextflow and Docker for deployable, scalable use by forensic practitioners.

## Results

### The learned embedding groups samples by site, not by season

The t-SNE projection of the 200-dimensional embeddings shows samples originating from the same collection point clustering together in the large majority of cases, despite having been collected in different seasons (Fig. 4). This indicates that collection point, rather than season, is the organizing variable of the embedding space. Because the triplet loss was never given season as a label, this grouping is a property the network recovered from the metagenomic profiles themselves, and it is the geometric precondition for everything that follows: if same-site samples from different seasons did not lie close together, no classifier built on these embeddings could generalize across time of year.

**Figure 4.**
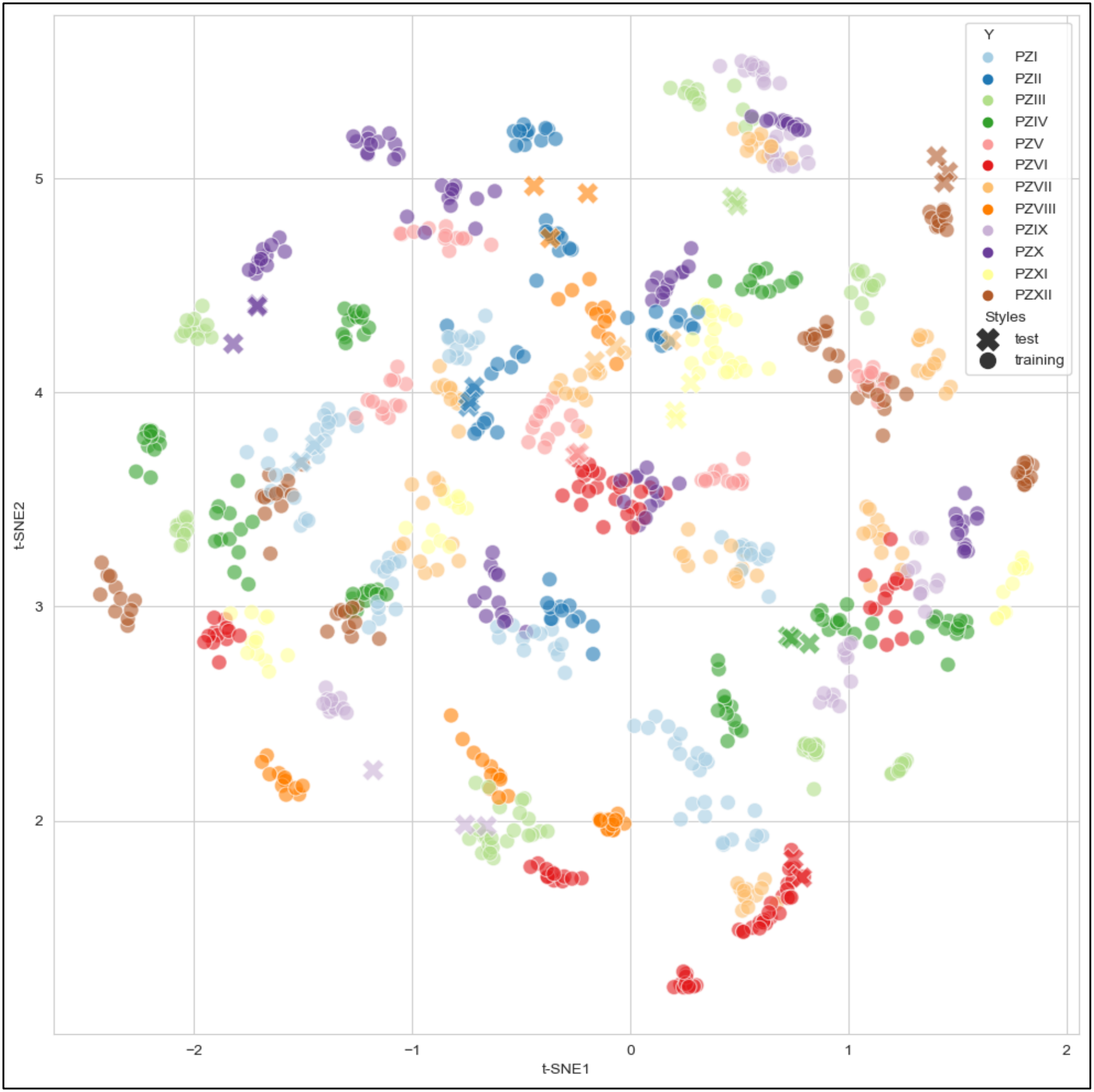
The learned embedding groups samples by collection point rather than by season. Two-dimensional t-SNE projection of the 200-dimensional embeddings for the full dataset of 947 samples. Each point is one sample. Colour denotes the collection area (PZI - PZXII, twelve areas) and marker style denotes the partition of the stratified 80/20 split, circles for training and crosses for test. Because each area comprises several collection points, a single colour appears as several separate tight clusters, and one such cluster corresponds to one collection point rather than to the area as a whole. Every collection point contributed samples in triplicate across all four sampling seasons, so a tight single-colour cluster necessarily groups samples collected at different times of year; season itself is not encoded in the plot. t-SNE preserves local neighbourhood structure but not global geometry, so distances between clusters carry no quantitative meaning and only the grouping of neighbouring points should be read from the projection. Per-collection-point performance is given in Supplementary Table S1.

### Transfer to targeted panel data

The networks were trained entirely on WMS profiles and, without retraining, were applied to samples generated with the targeted sequencing panel — a different enrichment chemistry, a different instrument, and significantly shallower sequencing per sample. Nevertheless, the system retained its accuracy, which makes the method deployable in forensic scenarios. The discovery performed once at whole metagenome depth can be implemented in casework using the DNA panel that a forensic laboratory can afford to operate on routinely. The enrichment chemistry underlying those samples was selected by independent technical validation of three target enrichment methods, in which hybridisation capture with Roche KAPA HyperPlus outperformed both amplicon-based alternatives with just 5 ng of input DNA (Marszałek et al., 2026).

On the targeted panel a total sum of 308 sequenced samples (80 samples from each of the seasons 2, 3 and 4 and 68 samples from season 1) the system reached a weighted F1 score of 0.94, label ranking average precision of 0.95, balanced categorical accuracy of 0.94, and coverage error of 1.50.

Per-class precision, recall and F1 across all eighty collection points are given in Supplementary Table S1. Micro-averaged precision, recall and F1 were each 0.94; macro averages were 0.94, 0.94 and 0.93; weighted averages 0.96, 0.94 and 0.94.

Performance of the classifier was not uniform. One collection point, PZVIIPP7, is reported with zero precision and recall over zero supporting instances, which indicates either erroneous sequencing or sample-labelling error upstream of the model, rather than failure to recognise the site. The point is retained in Supplementary Table S1 and in all averages reported above. Thus of the seventy-nine scored points, fifty-three were recovered perfectly. Twenty-six showed at least one error, and seven fell to an F1 score of 0.80 or below.

### Stability of microbial profiles on simulated evidence

Soil deposited on shoes and jeans and stored under three regimes retained its predictive signal unevenly across 324 panel-sequenced mock samples (Fig. 5, Tables 1 and 2); the deposition and storage design is shown in Fig. 5. The plant growth chamber preserved profiles best (mean F1 0.89), the cold room second (0.81) and room temperature worst (0.71), a ranking reproduced by label ranking average precision and balanced accuracy (Table 2). The separation between regimes is sharper than the means suggest: the weakest carrier under incubation and the strongest at room temperature both scored 0.81, so the two distributions barely overlap. Cold-room storage spanned the widest range of any regime, from 0.67 to 0.92, and was the only regime in which a clean carrier rather than a dirty one set the floor. Coverage error did not follow the same order, being lowest in the cold room (4.57) and highest at room temperature (8.63). Performance declined under all three regimes between one and twelve weeks, most steeply at room temperature (Fig. 5).

**Figure 5.**
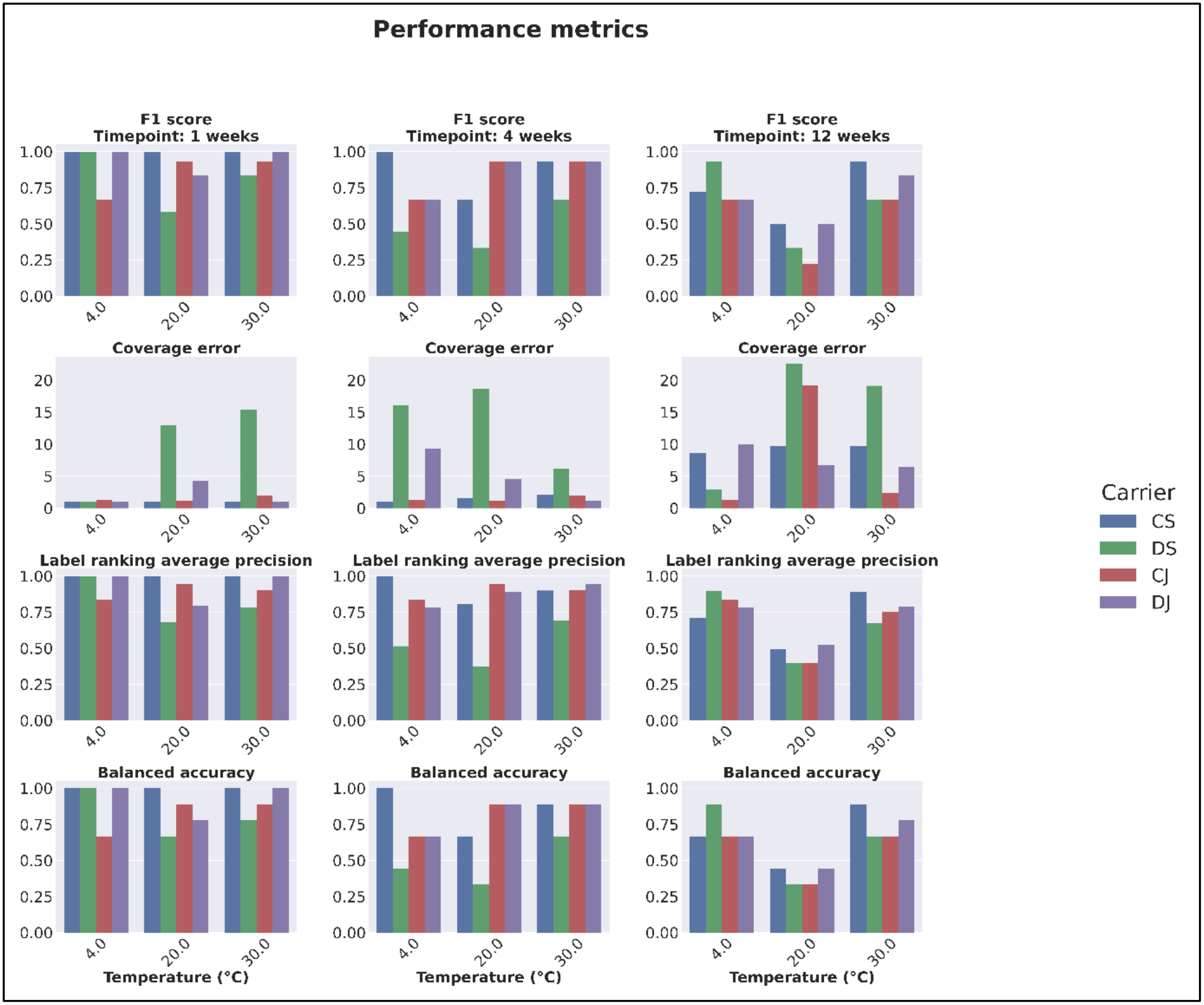
Classification performance on mock casework samples by storage regime, carrier and time. Three soil collection points was deposited on four carriers and stored under three regimes, with panel sequencing and inference repeated at three time points. Columns are time points (one week, four weeks and twelve weeks after deposition) and rows are evaluation metrics (F1 score, coverage error, label ranking average precision and balanced accuracy). Within each panel, bars are grouped by storage temperature — nominal set points of 4, 21 and 30 °C for the cold room (4 °C), ambient storage (21 °C) and the incubation chamber (30 °C) — and coloured by carrier: CS, clean shoes; DS, dirty shoes; CJ, clean jeans; DJ, dirty jeans, where dirty items had been worn for 48 hours before the test soil was applied. Each bar summarises nine samples, 324 in total. Coverage error (second row) is the only metric for which lower values indicate better performance, and it is measured on the scale of the eighty-way ranking rather than the interval from 0 to 1 used by the other three rows; its vertical axis is scaled accordingly. Samples taken on the day of deposition are not shown. Values aggregated over time points and storage conditions are given in Tables 1 and 2.

**Table 1.** Classification performance on mock casework samples, by carrier and storage regime. Values are means over three sampling time points (one week, one month and three months); n is the number of panel-sequenced samples, 324 in total. Carriers are clean and previously worn (dirty) shoe soles and clean and previously worn (dirty) jeans. Coverage error is the average number of ranked collection points that must be included to cover the true origin, so lower values indicate better performance; all other metrics increase with performance. LRAP, label ranking average precision.

| **Carrier** | **Storage regime** | **n** | **F1 score** | **Coverage error** | **LRAP** | **Balanced accuracy** |
|---|---|---|---|---|---|---|
| **Clean shoes** | Cold room, 4 °C | 27 | 0.921 | 3.52 | 0.903 | 0.889 |
|  | Room temperature, 21 °C | 27 | 0.805 | 4.07 | 0.766 | 0.704 |
|  | Incubator, 30 °C | 27 | 0.958 | 4.26 | 0.930 | 0.926 |
|  | *Mean* | *81* | *0.895* | *3.95* | *0.866* | *0.840* |
| **Dirty shoes** | Cold room, 4 °C | 27 | 0.831 | 6.67 | 0.803 | 0.778 |
|  | Room temperature, 21 °C | 27 | 0.476 | 18.07 | 0.483 | 0.444 |
|  | Incubator, 30 °C | 27 | 0.805 | 13.56 | 0.716 | 0.704 |
|  | *Mean* | *81* | *0.704* | *12.77* | *0.667* | *0.642* |
| **Clean jeans** | Cold room, 4 °C | 27 | 0.667 | 1.33 | 0.833 | 0.667 |
|  | Room temperature, 21 °C | 27 | 0.758 | 7.15 | 0.762 | 0.704 |
|  | Incubator, 30 °C | 27 | 0.872 | 2.11 | 0.851 | 0.815 |
|  | *Mean* | *81* | *0.766* | *3.53* | *0.815* | *0.729* |
| **Dirty jeans** | Cold room, 4 °C | 27 | 0.833 | 6.78 | 0.853 | 0.778 |
|  | Room temperature, 21 °C | 27 | 0.805 | 5.22 | 0.736 | 0.704 |
|  | Incubator, 30 °C | 27 | 0.933 | 2.85 | 0.910 | 0.889 |
|  | *Mean* | *81* | *0.857* | *4.95* | *0.833* | *0.790* |

**Table 2.** Classification performance on mock casework samples, by storage regime. Values are means across the four carriers and three sampling time points, with the range across carriers in parentheses; n is the number of panel-sequenced samples, 324 in total. The weakest carrier was clean jeans in the cold room (F1 0.667) and dirty shoes in the other two regimes (0.476 at room temperature, 0.805 in the incubator). Coverage error is the average number of ranked collection points that must be included to cover the true origin, so lower values indicate better performance; all other metrics increase with performance. Per-carrier values are given in Table 1. LRAP, label ranking average precision.

| **Storage regime** | **n** | **F1 score** | **Coverage error** | **LRAP** | **Balanced ac-curacy** |
|---|---|---|---|---|---|
| Cold room, 4 °C | 108 | 0.813<br>(0.667 - 0.921) | 4.57<br>(1.33 - 6.78) | 0.848<br>(0.803 - 0.903) | 0.778<br>(0.667 - 0.889) |
| Room temperature, 21 °C | 108 | 0.711<br>(0.476 - 0.805) | 8.63<br>(4.07 - 18.07) | 0.687<br>(0.483 - 0.766) | 0.639<br>(0.444 - 0.704) |
| Incubator, 30 °C | 108 | 0.892<br>(0.805 - 0.958) | 5.69<br>(2.11 - 13.56) | 0.852<br>(0.716 - 0.930) | 0.834<br>(0.704 - 0.926) |

Carrier mattered more than regime. Clean shoes retained the strongest signal (mean F1 0.90) and dirty shoes the weakest (0.70), the worst single condition being dirty shoes at room temperature (F1 0.48, balanced accuracy 0.44, coverage error 18.07; Table 1). Coverage error being the only metric that indicates better performance with lower value, separates two kinds of failure: dirty shoes averaged 12.77 against 3.53 - 4.95 for the other carriers, placing the correct collection point far down the ranking rather than just outside the top position. Jeans did not follow the pattern seen in shoes. Dirty jeans outperformed clean jeans under every regime (0.86 against 0.77), and clean jeans, though weak on F1, returned the lowest coverage error of any carrier (3.53), their errors being near misses; they were also the only carrier to improve monotonically with temperature, from 0.67 in the cold room to 0.87 under incubation. No condition reached an F1 score of 1.00, the highest being clean shoes under incubation at 0.96.

### Operating thresholds for casework

Probability thresholds were derived per carrier, storage condition and time point from the point at which the first false positive appeared. The resulting distributions were reviewed by forensic practitioners, who specified the storage conditions and the one-week time point that should govern calibration for operational use, and three thresholds were adopted on that basis (Fig. 6). The most conservative, 0.96, gives a true positive rate of 88% at a false positive rate of 0%; an intermediate threshold of 0.72 gives 90% true positives at 5% false positives; and the least conservative, 0.51, gives 95% true positives at 9% false positives. At 0.96 the system forgoes 12% of correct identifications in exchange for making none incorrect on this validation material; the availability of an operating point with no false positives is what makes the output usable for prioritizing lines of inquiry, where a false lead costs more than a missed one. The calibrated system was delivered as the final deliverable of project DOB-BIO/10/03/01/2019 and implemented by the Ardigen partner for deployment using Nextflow and Docker, reaching technology readiness level 6 to 7.

**Figure 6.**
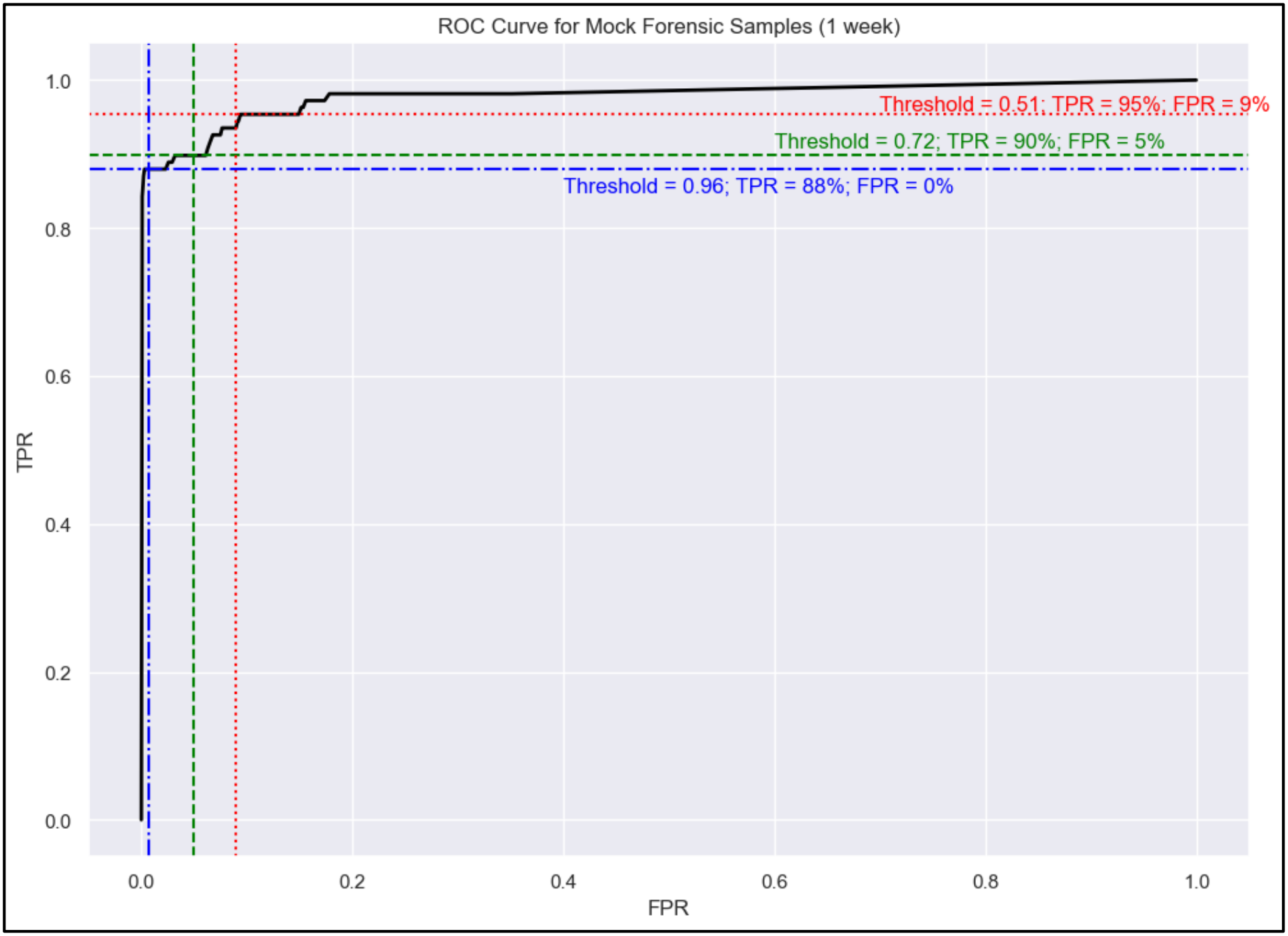
Receiver operating characteristic for mock casework samples one week after deposition, with the three calibrated probability thresholds. The curve pools the 108 mock samples sequenced at the one-week time point, across all three storage regimes and all four carriers. Each sample yields an independent probability for each of the 80 collection points; a decision counts as a true positive when the probability assigned to the sample’s true collection point exceeds the threshold and as a false positive when the probability assigned to any other point does. Three operating points, marked by paired vertical and horizontal lines, were selected in consultation with forensic practitioners: a conservative threshold of 0.96 (blue, dash-dot) giving a true positive rate of 88% at a false positive rate of 0%, placed immediately above the first false positive observed; an intermediate threshold of 0.72 (green, dashed) giving 90% at 5%; and a permissive threshold of 0.51 (red, dotted) giving 95% at 9%. Above a false positive rate of approximately 0.2 the curve is essentially flat, so the informative region is the left-hand fifth of the plot; the remainder corresponds to thresholds below the lowest calibrated value and has no operational use. TPR, true positive rate; FPR, false positive rate.

### Taxonomy of the panel targets

The classification features were not selected by taxonomy, but they can be placed in one after the fact. Classifying the 1015 features by translated search against GTDB R226 proteins placed 915 (90.1%) at domain level or below (829 bacterial, 86 archaeal); the remaining 100 (9.9%) received no assignment at domain level (Fig. 7A). Assignment fell steadily with rank: 87.0% to phylum, 81.5% to family, 75.4% to genus and 56.9% to species.

**Figure 7.**
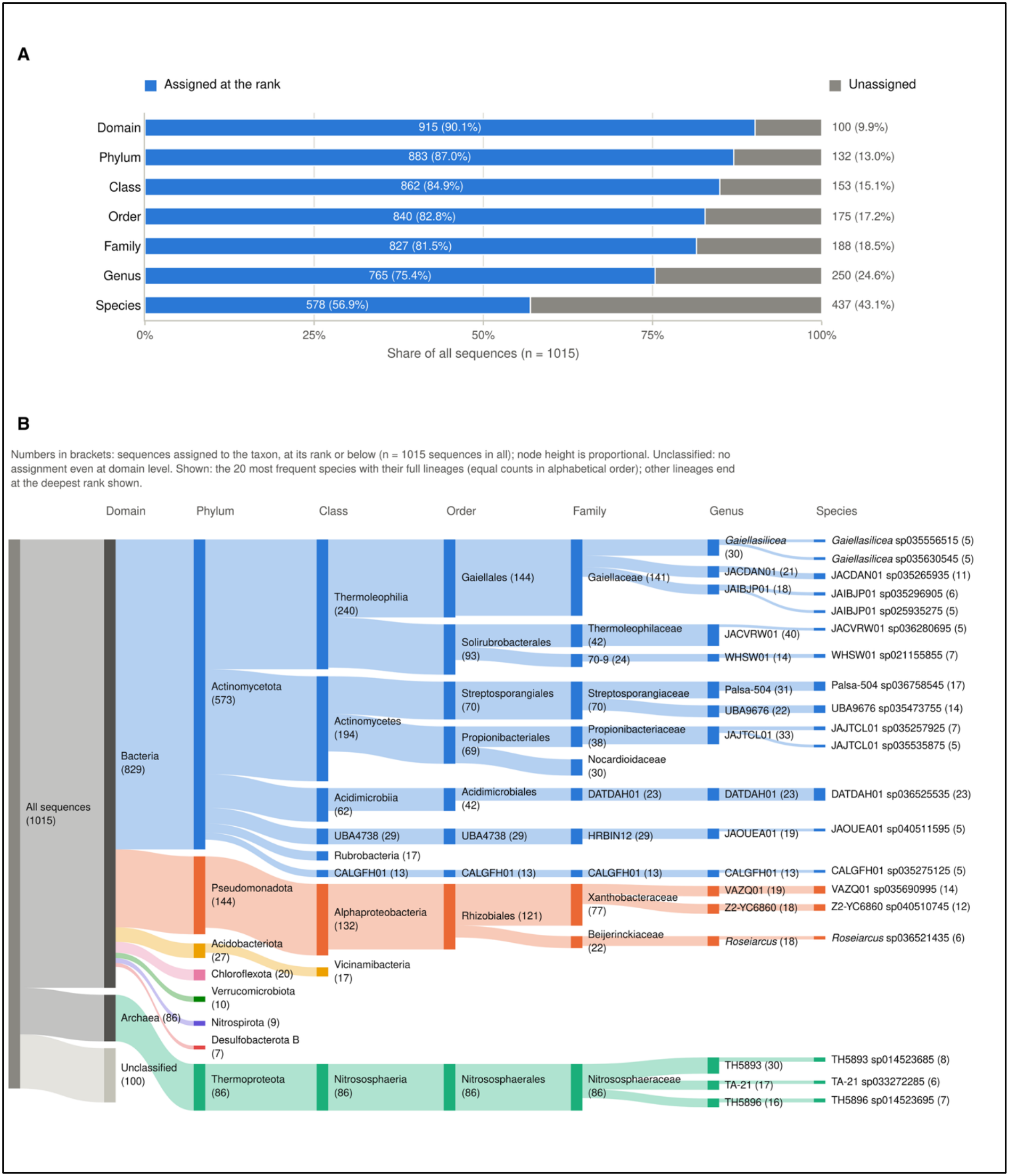
Taxonomic placement of the 1015 classification features against the Genome Taxonomy Database, release 226 (GTDB R226). (A) Share of features assigned at each rank, from domain to species. A feature counts as assigned at a rank when its label lies at that rank or below; unassigned features were labelled only at a higher rank or not classified at all. Values are numbers of features and percentages of all 1015. (B) Lineages of the features from domain to species. Numbers in brackets give the features assigned to a taxon at its rank or below, node height is proportional to that number, and colour denotes phylum. The 20 most frequent species-rank labels are shown with their full lineages, with equal counts ordered alphabetically; other lineages end at the deepest rank shown. Unclassified features had no assignment at domain level. Latin genus names are in italics, and alphanumeric names are GTDB placeholders. Genus- and species-rank labels denote the nearest GTDB relative, not an identification.

The names behind those assignments are the informative part. Labels carrying Latin names fell from 87.0% of the panel at phylum to 63.7% at family, 20.5% at genus and 2.0% at species. Of the 765 features placed in a genus, 557 (72.8%) fall in lineages designated only by alphanumeric GTDB placeholders, and only 20 features in the whole panel take a named binomial species as their species-rank label. Eight of the ten most frequent genera, and all ten of the most frequent species, are placeholders (Fig. 7B). The panel is therefore taxonomically placeable but largely unnamed: most of its features derive from soil lineages without a validly named representative. Actinomycetota account for 56.5% of all features, dominated by the class Thermoleophilia (23.7%, mainly Gaiellales and Solirubrobacterales), followed by Pseudomonadota at 14.2%, mostly Rhizobiales. All 86 archaeal features belong to the Nitrososphaeraceae. The technology testing panel (Marszałek et al., 2026) showed the same pattern of placement without names: 175 of its 200 sequences (87.5%) were placed at domain level and 132 at genus rank, of which 119 carried placeholder names, 87 of them in the single genus VAZQ01, and only two sequences took a named species as their label (Supplementary Fig. S2).

## Discussion

Treating soil provenance as a re-identification problem rather than a classification problem changes what has to be learned. In this study a classifier must carve eighty decision regions out of a 1015-dimensional space using fewer observations than dimensions. A metric learner has only to arrange samples so that those sharing an origin lie close together, and the arrangement it learns does not depend on how many sites exist or how many examples each contributes. On this dataset that distinction was worth more than any choice of classifier: a triplet loss formulated for face recognition, applied to reference-free metagenomic features, recovered collection point with an F1 score of 0.94. The embedding approach reduces the dimensionality itself, from 1015 features to 200 coordinates, before any decision is made.

The features themselves are the second departure from current practice. Microbiome geolocation has largely been built on relative abundances of identified taxa, and mGPS demonstrates how far that can be taken - source urban area for 92% of urban samples, within-area sites a few hundred meters apart. But any such system is bounded by what reference databases can name, and for soil that bound is severe: GTDB R226 places 90.1% of the present panel in a lineage, yet 72.8% of its genus-rank labels are alphanumeric placeholders and only 2.0% of features take a named species as their nearest relative. The signal is placeable but unnamed: it sits in lineages that genome sequencing has catalogued and microbiology has not described. Placement is also not quantification: at that distance from any reference, mapping-based profiling could not have measured these features reliably, which is why they were discovered without one. The present results show that a system which never consults a taxonomy at all can resolve collection points within a single, environmentally homogeneous country. The signal does not require biological identification to be usable.

That is also the main cost of the approach. A feature placed in a lineage known only by a placeholder name supports little biological narrative, which creates a need for characterization of metagenomically assembled genomes, to enable the examiners to be able to answer the question, why given marker (sequence) is specific to the particular field. With 87% of the panel placed to at least phylum, a lineage-level account is within reach and this direction is going to be addressed in subsequent studies based on taxonomic profiling. Embeddings learned from whole metagenome profiles applied, without retraining, to data from a hybridization capture panel on a different instrument at roughly a hundredth of the sequencing depth enable use of whole metagenome insights at much lower cost. Discovery can therefore be performed once, while casework runs on a targeted Massive Parallel Sequencing (MPS) assay a forensic laboratory can afford to operate routinely. The resulting system was delivered as deployable software and reached technology readiness level 6 to 7.

The mock casework exposed where the approach needs further research, development and calibration. Storage mattered less than anticipated: profiles held up in the cold room and in the incubator, and only ambient storage produced substantial drift. Prior occupancy of the carrier mattered more — but only on shoes. Dirty soles lost 0.19 in mean F1 relative to clean ones, and their errors were gross rather than marginal: coverage error rose to 12.77 against 3.95 for clean shoes, placing the true site a dozen positions down an eighty-way ranking. Jeans showed no such penalty as dirty jeans outperformed clean jeans under every regime, and clean jeans’ weak F1 came with the lowest coverage error of any carrier, the signature of near misses rather than confusion; the indigo dyes that make denim a polymerase inhibitor explain that pattern better than mixture does (Larkin and Harbison, 1999; El-Shorbagy et al., 2022). Mixture therefore limits the method where a carrier accumulates material, as a treaded sole does and a trouser leg does not. Where a questioned item bears material from more than one location, a system that assigns a single origin per sample is working outside its design assumptions, and mixture deconvolution for metagenomic profiles is the challenge to address in subsequent studies.

Three further limitations bear on how these results should be read. First, the evaluation split was stratified by season and collection point rather than blind to them, so the reported metrics measure recognition of sites the system has seen sampled, not extrapolation to an unsampled time of year; the panel-transfer and mock casework evaluations, which are independent of that split, carry more weight accordingly. Second, the system is closed-set: it returns probabilities over eighty known sites and has no mechanism to reject a sample originating somewhere else, which could be addressed by either discriminator neural network or much denser, subsequent sampling and sequencing. Third, the study covers one country over one annual cycle, and the stability of these signatures across years, or after fire, flood or drought should be a subject of further investigation.

Whether these limits can be lifted is the useful question, and for the two that matter most in casework the routes are concrete. The classifier already emits eighty independent probabilities rather than a single choice, so the architecture can in principle report more than one contributing origin; what it lacks is training data of that kind, which synthetic mixtures of known composition could supply. Open-set rejection, trained against samples from outside the sampled region, would let the system decline to answer rather than return its best available match. Extensions of the loss, such as the quadruplet formulation developed for person re-identification (Chen et al., 2017), may sharpen both by separating same-source from different-source distributions further. The remaining weakness, the absence of biological interpretation, may not need lifting by reference-free means at all: a hybrid in which taxonomically annotated markers carry the explanation while unnamed features carry the discrimination would keep the resolution demonstrated here and restore an account of why a sample was placed where it was. A ranked list of candidate origins with calibrated probabilities is an investigative output: it narrows where to look, as predictions of externally visible characteristics, biogeographic ancestry or age narrow a suspect pool, without being presented in court. Forensic science has long distinguished investigative from evaluative reporting (Brümmer and du Preez, 2006; Willis et al., 2015; Meuwly et al., 2017), and the thresholds developed here sit on the investigative side: the conservative point at 0.96, chosen with practitioners, trades sensitivity for the near-elimination of false leads, which is an investigator’s trade rather than a court’s. Were evidential use ever contemplated, with current forensic standards, the output would have to be restated as a likelihood ratio under competing propositions and validated accordingly, and the embedding distances are well suited to that - bounded, comparable between samples, already the output of a same-source/different-source formulation. The use of eDNA and metagenomic insights is gaining a worldwide attention and enables to expand the forensic standards into BioData Science oriented methods, as demonstrated by the MicroDentify company(Att utnyttja bakterier och AI för att lösa brott, n.d.; Microdentify – Every contact leaves a trace, n.d.), recognized by the Royal Swedish Academy of Engineering Sciences and included in the list of scientific breakthroughs of 2026.

What this work establishes is that metagenomic insights could serve as forensic evidence and provide broader understanding of the crime environment than a single result. Geographic identity in soil is recoverable at the scale of individual collection points, from sequence features that reference databases can place but mostly cannot name, by a model borrowed intact from face recognition, at a computational cost a forensic laboratory can meet. The remaining obstacles - mixture, open-set rejection, and evidential calibration - are specific, and none of them is a reason to doubt that the signal is there.

## Data availability

The datasets generated and/or analyzed during the current study are available from the corresponding author on reasonable request.

## Ethics statement

Ethical approval was not required for this study, which used environmental soil samples and involved no human or animal subjects. The shoes and jeans used in the mock casework were worn by members of the research team; no human samples or personal data were collected.

## Acknowledgments

We gratefully acknowledge Polish high-performance computing infrastructure PLGrid (HPC Center: ACK Cyfronet AGH) for providing computer facilities and support within computational grant no. PLG/2022/015297 and PLG/2026/019419.

The study was supported by Regional Center for Digital Medicine at Pomeranian Medical University in Szczecin, agreement no. 2023/ABM/02/00006-00, funded by the Medical Research Agency.

We are profoundly thankful to the authors of the MetaGraph framework(Karasikov et al., 2025) for the early access, assistance in setting up the software for HPC and Cloud use and assistance is choosing the correct set of parameters for our data.

Parts of this work appear in the doctoral thesis of MBK — BioData Science in modern genomics : from information theory to forensics (Kowalski, 2025).

## Generative AI statement

The authors used Claude (Anthropic; Opus 5.5, Fable 5.2, accessed through Claude Code; November 2026) to assist with preparing figures and checking the manuscript against the journal’s requirements. The authors reviewed and edited all output and take full responsibility for the content of this publication.

## Author contributions

MBK: methodology, software, formal analysis, visualization, manuscript writing. KM: manuscript editing, sequencing of targeted panel. AF: preliminary taxonomical analysis of the classification panel. AJ: sequencing of whole metagenome data. AW: sequencing of whole metagenome data. MS: selection of soil samples. BS: containerization of the software. KM-Z: Organization of final delivery development. RP: sequencing. RZ-P: funding acquisition, project administration. AO: forensic expertise, sample collection organization, WB: conceptualization, project supervision, manuscript editing. PPŁ: conceptualization, data management, data overseeing, manuscript editing. All authors reviewed the manuscript and approved the submitted version.

## References

3.2.4.3.3. sklearn.ensemble.ExtraTreesClassifier — scikit-learn 0.22.2 documentation (n.d.). Available at: https://scikit-learn.org/0.22/modules/generated/sklearn.ensemble.ExtraTreesClassifier.html?highlight=extra%20trees#sklearn.ensemble.ExtraTreesClassifier (Accessed February 4, 2025).

Abadi, M., Agarwal, A., Barham, P., Brevdo, E., Chen, Z., Citro, C., et al. (2015). TensorFlow: Large-Scale Machine Learning on Heterogeneous Systems. Available at: https://www.tensorflow.org/

Afshinnekoo, E., Meydan, C., Chowdhury, S., Jaroudi, D., Boyer, C., Bernstein, N., et al. (2015). Geospatial Resolution of Human and Bacterial Diversity with City-Scale Metagenomics. Cell Systems 1, 72–87. doi: 10.1016/j.cels.2015.01.001

Allwood, J. S., Fierer, N., and Dunn, R. R. (2020). The Future of Environmental DNA in Forensic Science. Appl Environ Microbiol 86, e01504–19. doi: 10.1128/AEM.01504-19

Att utnyttja bakterier och AI för att lösa brott (n.d.). Available at: https://www.iva.se/det-iva-gor/utmarkelser/iva-listan/att-utnyttja-bakterier-och-ai-for-att-losa-brott/ (Accessed November 19, 2026).

bcl2fastq2 Conversion Software v2.20 Software Guide (15051736) (n.d.).

Bray, N. L., Pimentel, H., Melsted, P., and Pachter, L. (2016). Near-optimal probabilistic RNA-seq quantification. Nature biotechnology 34, 525–527.

Brümmer, N., and du Preez, J. (2006). Application-independent evaluation of speaker detection. Computer Speech & Language 20, 230–275. doi: 10.1016/j.csl.2005.08.001

Casimiro-Soriguer, C. S., Loucera, C., Perez Florido, J., López-López, D., and Dopazo, J. (2019). Antibiotic resistance and metabolic profiles as functional biomarkers that accurately predict the geographic origin of city metagenomics samples. Biology Direct 14, 15. doi: 10.1186/s13062-019-0246-9

Caswell, T. A., Droettboom, M., Hunter, J., Firing, E., Lee, A., Nielsen, J. H., et al. (2018). matplotlib/matplotlib v3.0.0. doi: 10.5281/zenodo.1420605

Chen, S., Zhou, Y., Chen, Y., and Gu, J. (2018). fastp: an ultra-fast all-in-one FASTQ preprocessor. Bioinformatics 34, i884–i890. doi: 10.1093/bioinformatics/bty560

Chen, W., Chen, X., Zhang, J., and Huang, K. (2017). Beyond triplet loss: a deep quadruplet network for person re-identification. doi: 10.48550/arXiv.1704.01719

Chollet, F. and others (2015). Keras. Available at: https://github.com/keras-team/keras

Danko, D., Bezdan, D., Afshin, E. E., Ahsanuddin, S., Bhattacharya, C., Butler, D. J., et al. (2021). A global metagenomic map of urban microbiomes and antimicrobial resistance. Cell 184, 3376. doi: 10.1016/j.cell.2021.05.002

El-Shorbagy, H. M., El-Liethy, S. S., Moussa, M. K., and Elghor, A. A. (2022). Carrier RNA is a key factor affecting fully integrated short tandem repeats profiling in challenging forensic samples models. JoBAZ 83, 24. doi: 10.1186/s41936-022-00286-7

Ewels, P. A., Peltzer, A., Fillinger, S., Patel, H., Alneberg, J., Wilm, A., et al. (2020). The nfcore framework for community-curated bioinformatics pipelines. Nat Biotechnol 38, 276–278. doi: 10.1038/s41587-020-0439-x

Ewels, P., Magnusson, M., Lundin, S., and Käller, M. (2016). MultiQC: summarize analysis results for multiple tools and samples in a single report. Bioinformatics 32, 3047–3048. doi: 10.1093/bioinformatics/btw354

Fierer, N. (2017). Embracing the unknown: disentangling the complexities of the soil microbiome. Nat Rev Microbiol 15, 579–590. doi: 10.1038/nrmicro.2017.87

Fitzpatrick, R. W., and Donnelly, L. J. (2021). An introduction to forensic soil science and forensic geology: a synthesis. SP 492, 1–32. doi: 10.1144/SP492-2021-81

Habtom, H., Demanèche, S., Dawson, L., Azulay, C., Matan, O., Robe, P., et al. (2017). Soil characterisation by bacterial community analysis for forensic applications: A quantitative comparison of environmental technologies. Forensic Science International: Genetics 26, 21–29. doi: 10.1016/j.fsigen.2016.10.005

Harris, C. R., Millman, K. J., van der Walt, S. J., Gommers, R., Virtanen, P., Cournapeau, D., et al. (2020). Array programming with NumPy. Nature 585, 357–362. doi: 10.1038/s41586-020-2649-2

Hunter, J. D. (2007). Matplotlib: A 2D Graphics Environment. Computing in Science & Engineering 9, 90–95. doi: 10.1109/MCSE.2007.55

Karasikov, M., Mustafa, H., Danciu, D., Kulkov, O., Zimmermann, M., Barber, C., et al. (2025). Efficient and accurate search in petabase-scale sequence repositories. Nature 647, 1036–1044. doi: 10.1038/s41586-025-09603-w

Kawulok, J., and Deorowicz, S. (2015). CoMeta: Classification of Metagenomes Using kmers. PLOS ONE 10, e0121453. doi: 10.1371/journal.pone.0121453

Kawulok, J., Kawulok, M., and Deorowicz, S. (2019). Environmental metagenome classification for constructing a microbiome fingerprint. Biology Direct 14, 20. doi: 10.1186/s13062-019-0251-z

Kowalski, M. (2025). BioData Science in modern genomics : from information theory to forensics. Available at: https://ruj.uj.edu.pl/handle/item/563662 (Accessed November 18, 2026).

Krakau, S., Straub, D., Gourlé, H., Gabernet, G., and Nahnsen, S. (2022). nf-core/mag: a best-practice pipeline for metagenome hybrid assembly and binning. NAR Genom Bioinform 4, lqac007. doi: 10.1093/nargab/lqac007

Kreil, D. P., Łabaj, P. P., and Dopazo, J. (2021). Critical Assessment of Massive Data Analysis (CAMDA) Annual Conference: The Hi-Res Cancer Data Integration Challenge, CMap Drug Safety Challenge and Metagenomic Geolocation Challenge. Frontiers in Genetics, Computational Genomics, Research Topics. Available at: https://www.frontiersin.org/research-topics/17438/critical-assessment-of-massive-data-analysis-camdaannual-conference-the-hi-res-cancer-data-integration-challenge-cmap-drug-safety-challenge-and-metagenomic-geolocation-challenge/magazine (Accessed November 8, 2026).

Kruchten, N., Seier, A., and Parmer, C. (2025). An interactive, open-source, and browser-based graphing library for Python. doi: 10.5281/zenodo.14503524

Kursa, M. B., and Rudnicki, W. R. (2010). Feature Selection with the Boruta Package. Journal of Statistical Software 36, 1–13. doi: 10.18637/jss.v036.i11

Larkin, A., and Harbison, S. (1999). An improved method for STR analysis of bloodstained denim. Int J Leg Med 112, 388–390. doi: 10.1007/s004140050020

Lloyd, K. G., Steen, A. D., Ladau, J., Yin, J., and Crosby, L. (2018). Phylogenetically Novel Uncultured Microbial Cells Dominate Earth Microbiomes. mSystems 3, 10.1128/msystems.00055-18. doi: 10.1128/msystems.00055-18

Marszałek, K., Kowalski, M. B., Jagiełło, A., Woźniak, A., Herda, K., Płoski, R., et al. (2026). Evaluation of targeted Massively Parallel Sequencing methods for forensic metagenomics. Appl Microbiol Biotechnol 110, 294. doi: 10.1007/s00253-026-13944-5

McKinney, W. (2010). Data Structures for Statistical Computing in Python. Proceedings of the 9th Python in Science Conference, 51–56. doi: 10.25080/Majora-92bf1922-00a

Meuwly, D., Ramos, D., and Haraksim, R. (2017). A guideline for the validation of likelihood ratio methods used for forensic evidence evaluation. Forensic Sci Int 276, 142–153. doi: 10.1016/j.forsciint.2016.03.048

Microdentify – Every contact leaves a trace (n.d.). Available at: https://microdentify.com/ (Accessed November 19, 2026).

Mirdita, M., Steinegger, M., Breitwieser, F., Söding, J., and Levy Karin, E. (2021). Fast and sensitive taxonomic assignment to metagenomic contigs. Bioinformatics 37, 3029–3031. doi: 10.1093/bioinformatics/btab184

Mirdita, M., Steinegger, M., and Söding, J. (2019). MMseqs2 desktop and local web server app for fast, interactive sequence searches. Bioinformatics 35, 2856–2858. doi: 10.1093/bioinformatics/bty1057

Morgulis, A., Coulouris, G., Raytselis, Y., Madden, T. L., Agarwala, R., and Schäffer, A. A. (2008). Database indexing for production MegaBLAST searches. Bioinformatics 24, 1757–1764. doi: 10.1093/bioinformatics/btn322

O’Leary, N. A., Wright, M. W., Brister, J. R., Ciufo, S., Haddad, D., McVeigh, R., et al. (2016). Reference sequence (RefSeq) database at NCBI: current status, taxonomic expansion, and functional annotation. Nucleic Acids Res 44, D733–D745. doi: 10.1093/nar/gkv1189

Oliveira, M., Marszałek, K., Kowalski, M., Frolova, A., Łabaj, P. P., Branicki, W., et al. (2024). Sequencing Technologies in Forensic Microbiology: Current Trends and Advancements. Forensic Sciences 4, 523–545. doi: 10.3390/forensicsci4040035

Parks, D. H., Chuvochina, M., Rinke, C., Mussig, A. J., Chaumeil, P.-A., and Hugenholtz, P. (2022). GTDB: an ongoing census of bacterial and archaeal diversity through a phylogenetically consistent, rank normalized and complete genome-based taxonomy. Nucleic Acids Res 50, D785–D794. doi: 10.1093/nar/gkab776

Parks, D., and Hugenholtz, P. (n.d.). Genome Taxonomy Database r226.0. doi: 10.15468/dpzg84

Pedregosa, F., Varoquaux, G., Gramfort, A., Michel, V., Thirion, B., Grisel, O., et al. (2011). Scikit-learn: Machine Learning in Python. Journal of Machine Learning Research 12, 2825–2830.

Robinson, J. M., Pasternak, Z., Mason, C. E., and Elhaik, E. (2021). Forensic Applications of Microbiomics: A Review. Front. Microbiol. 11, 608101. doi: 10.3389/fmicb.2020.608101

Ryan, F. J. (2019). Application of machine learning techniques for creating urban microbial fingerprints. Biology Direct 14, 13. doi: 10.1186/s13062-019-0245-x

Schroff, F., Kalenichenko, D., and Philbin, J. (2015). FaceNet: A Unified Embedding for Face Recognition and Clustering., in 2015 IEEE Conference on Computer Vision and Pattern Recognition (CVPR), 815–823. doi: 10.1109/CVPR.2015.7298682

scikit-learn-contrib/boruta_py (2026). Available at: https://github.com/scikit-learn-contrib/boruta_py (Accessed November 19, 2026).

Stamouli, S., Beber, M. E., Normark, T., Christensen, T. A., Andersson-Li, L., Borry, M., et al. (2023). nf-core/taxprofiler: highly parallelised and flexible pipeline for metagenomic taxonomic classification and profiling. 2023.10.20.563221. doi: 10.1101/2023.10.20.563221

TensorFlow Addons Losses: TripletSemiHardLoss (n.d.). TensorFlow. Available at: https://www.tensorflow.org/addons/tutorials/losses_triplet (Accessed April 5, 2025).

The pandas development team (2025). pandas-dev/pandas: Pandas. doi: 10.5281/zenodo.17229934

The Python Language Reference (n.d.). Python documentation. Available at: https://docs.python.org/3/reference/index.html (Accessed November 19, 2026).

Trevors, J. T. (2010). One gram of soil: a microbial biochemical gene library. Antonie van Leeuwenhoek 97, 99–106. doi: 10.1007/s10482-009-9397-5

Van Rossum, G., and Drake, F. L. (2009). Python 3 Reference Manual. Scotts Valley, CA: CreateSpace.

Walker, A. R., and Datta, S. (2019). Identification of city specific important bacterial signature for the MetaSUB CAMDA challenge microbiome data. Biol Direct 14, 11. doi: 10.1186/s13062-019-0243-z

Waskom, M., Botvinnik, O., O’Kane, D., Hobson, P., Ostblom, J., Lukauskas, S., et al. (2018). mwaskom/seaborn: v0.9.0 (July 2018). doi: 10.5281/zenodo.1313201

Waskom, M. L. (2021). Seaborn: Statistical data visualization. Journal of Open Source Software 6, 3021. doi: 10.21105/joss.03021

Willis, S., Kenna, L., Dermott, S., Donnell, G., Barrett, A., Rasmusson, B., et al. (2015). ENFSI guideline for evaluative reporting in forensic science.

Yates, J. A. F., Krakau, S., S, D. A., Straub, D., Rosenbaum, A., Downie, J., et al. (2026a). nfcore/mag: mag 5.4.2 - Yellow Frog patch. doi: 10.5281/zenodo.19348341

Yates, J. A. F., Stamouli, S., Andersson-Li, L., bot, nf-core, Beber, M. E., Mesilaakso, L., et al. (2026b). nf-core/taxprofiler: v2.0.0 - Crazy Corgi. doi: 10.5281/zenodo.19594897

Zhang, Y., McCarthy, L., Ruff, E., and Elhaik, E. (2024). Microbiome Geographic Population Structure (mGPS) Detects Fine-Scale Geography. Genome Biology and Evolution 16, evae209. doi: 10.1093/gbe/evae209

Zhang, Z., Schwartz, S., Wagner, L., and Miller, W. (2000). A Greedy Algorithm for Aligning DNA Sequences. Journal of Computational Biology 7, 203–214. doi: 10.1089/10665270050081478

Zhu, C., Miller, M., Lusskin, N., Mahlich, Y., Wang, Y., Zeng, Z., et al. (2019). Fingerprinting cities: differentiating subway microbiome functionality. Biology Direct 14, 19. doi: 10.1186/s13062-019-0252-y

