## Supplement for "Triplet loss metric learning re-identifies the origin of soil samples from reference-free metagenomic features"

#### Taxonomic classification with MMseqs2 and GTDB

##### Query sequences

Two sets of nucleotide sequences were classified: the 1015 classification features of the SMAFT panel (150 - 6,500 nt, median 305 nt) and the 200 sequences of the technology testing panel (230 - 934 nt, median 292.5 nt(Marszałek et al., 2026)).

##### Reference database

The reference was built from release 226 of the Genome Taxonomy Database (GTDB R226, release 226.0) (Parks and Hugenholtz, n.d.). The amino acid sequences of all protein-coding genes of the species-representative genomes, predicted with Prodigal by GTDB, and the bacterial and archaeal taxonomy files were downloaded from the GTDB data server and verified against the release MD5 checksums. The set comprised 437238178 protein sequences from 143614 genomes. The GTDB lineages were converted to an NCBI-style taxonomy dump (181960 nodes), so that each protein inherited the lineage of its genome, and the database was built with MMseqs2 version 18.8cc5c (Mirdita et al., 2021) following the steps of its own `databases GTDB` routine (`tar2db`, `createdb`, `createtaxdb --tax-mapping-mode 1`), which otherwise retrieves only the latest release.

##### Classification

Each set was classified in one run of the MMseqs2 `easy-taxonomy` workflow with default parameters. Open reading frames were extracted from all six reading frames, with a minimum length of 30 codons. A frame ran from any codon to the next stop codon, so no start codon was required and frames truncated at the ends of a sequence were kept. Translation used the standard genetic code, which differs from the bacterial code only in start codons, not used here. Frames were first screened with a fast search (sensitivity 2, one hit per frame, ungapped rescoring, E-value $\leq 100$), and frames without minimal similarity to the reference were discarded. The remaining frames were searched against the reference at sensitivity 2 with E-value $\leq 1$, up to 30 accepted and 5 rejected alignments, score-only alignment, the BLOSUM62 matrix with gap costs of 11 and 1, compositional bias correction and at most 300 prefilter candidates per frame. Each frame was assigned the lowest common ancestor of its top hit and of all candidates scoring at least as well as the top hit over the region aligned to it (approximate 2bLCA, LCA mode 3). Each frame then contributed a weight of $-\log(\text{E-value})$ to its taxon and to every taxon above it, and the sequence received the most specific taxon whose share of the total weight reached the majority threshold of 0.5 (vote mode 1). Because alignments were score-only, the identities reported for top hits are estimates derived from the alignment score, and alignment coverage was not computed.

##### Summaries and checks

Assignments were summarised at the seven GTDB ranks, from domain to species. A sequence was counted as assigned at a rank when its label lay at that rank or below, as unassigned at a rank when it was labelled only at a higher rank or not at all, and as unclassified when it had no hit or its lowest common ancestor fell at the root of the taxonomy. Sequences whose top hit had an E-value above $10^{-5}$ or an estimated identity below 0.30 were flagged as weak evidence; the flag is reported in Supplementary Tables S3 and S4 and no assignment was removed. Taxa with equal counts were ordered alphabetically in all tables and figures. The per-sequence lineages used for the figures were rebuilt from the MMseqs2 taxonomy report and checked against the lineage that MMseqs2 writes for each sequence, with no mismatches, and against the clade counts of the report. Analyses were run in Python (v3.13.9) (Van Rossum and Drake, 2009; The Python Language Reference, n.d.) with pandas (v2.3.3) (McKinney, 2010; The pandas development team, 2025) and NumPy (v2.3.4) (Harris et al., 2020); figures were drawn with Plotly (v6.5.2) (Kruchten et al., 2025) and exported with Kaleido (v0.2.1).

### Supplementary materials

**Supplementary Table S1.** Per-collection-point classification performance on targeted-panel samples. Collection points are coded PZ<area>PP<point>, the Roman numeral identifying one of the twelve collection areas and the final digit the collection point within it. Prec., precision; Rec., recall. Underlined entries mark the 27 collection points scoring below 1.00 on at least one metric; the remaining 53 were recovered perfectly. PZVIIPP7 contributed no samples to the evaluation, so its precision, recall and F1 are reported as zero; it is retained in all four averages, which lowers the macro F1 from 0.946 over the 79 scored points to 0.934 over all 80. Micro averages pool decisions across all points, macro averages weight every point equally, weighted averages weight each point by its number of samples, and sample averages are computed per sample and then averaged. Evaluation used 308 targeted-panel samples in total.

| Collection point | Prec. | Rec. | F1 |
|---|---|---|---|
| PZIPP1 | 1.00 | 1.00 | 1.00 |
| PZIPP2 | 1.00 | 1.00 | 1.00 |
| PZIPP3 | 0.50 | 1.00 | 0.67 |
| PZIPP4 | 0.75 | 1.00 | 0.86 |
| PZIPP5 | 1.00 | 0.80 | 0.89 |
| PZIPP6 | 1.00 | 1.00 | 1.00 |
| PZIPP7 | 1.00 | 1.00 | 1.00 |
| PZIPP8 | 1.00 | 1.00 | 1.00 |
| PZIIPP1 | 1.00 | 1.00 | 1.00 |
| PZIIPP2 | 1.00 | 1.00 | 1.00 |
| PZIIPP3 | 1.00 | 0.80 | 0.89 |
| PZIIPP4 | 1.00 | 1.00 | 1.00 |
| PZIIPP5 | 1.00 | 1.00 | 1.00 |
| PZIIIPP1 | 1.00 | 0.80 | 0.89 |
| PZIIIPP2 | 1.00 | 1.00 | 1.00 |
| PZIIIPP3 | 1.00 | 1.00 | 1.00 |
| PZIIIPP4 | 1.00 | 1.00 | 1.00 |
| PZIIIPP5 | 1.00 | 1.00 | 1.00 |
| PZIIIPP6 | 1.00 | 0.80 | 0.89 |
| PZIIIPP7 | 0.75 | 1.00 | 0.86 |
| PZIIIPP8 | 1.00 | 1.00 | 1.00 |
| PZIVPP1 | 1.00 | 1.00 | 1.00 |
| PZIVPP2 | 1.00 | 0.75 | 0.86 |
| PZIVPP3 | 1.00 | 1.00 | 1.00 |
| PZIVPP4 | 0.75 | 0.75 | 0.75 |
| PZIVPP5 | 1.00 | 1.00 | 1.00 |
| PZIVPP6 | 0.75 | 1.00 | 0.86 |

| Collection point | Prec. | Rec. | F1 |
|---|---|---|---|
| PZVIIPP1 | 1.00 | 1.00 | 1.00 |
| PZVIIPP2 | 1.00 | 0.67 | 0.80 |
| PZVIIPP3 | 1.00 | 1.00 | 1.00 |
| PZVIIPP4 | 0.75 | 1.00 | 0.86 |
| PZVIIPP5 | 1.00 | 1.00 | 1.00 |
| PZVIIPP6 | 1.00 | 0.80 | 0.89 |
| PZVIIPP7 | 0.00 | 0.00 | 0.00 |
| PZVIIPP8 | 1.00 | 1.00 | 1.00 |
| PZVIIIPP1 | 1.00 | 0.80 | 0.89 |
| PZVIIIPP2 | 1.00 | 1.00 | 1.00 |
| PZVIIIPP3 | 0.75 | 1.00 | 0.86 |
| PZVIIIPP4 | 1.00 | 1.00 | 1.00 |
| PZVIIIPP5 | 0.75 | 1.00 | 0.86 |
| PZIXPP1 | 0.75 | 1.00 | 0.86 |
| PZIXPP2 | 0.75 | 1.00 | 0.86 |
| PZIXPP3 | 1.00 | 1.00 | 1.00 |
| PZIXPP4 | 1.00 | 1.00 | 1.00 |
| PZIXPP5 | 1.00 | 0.80 | 0.89 |
| PZXPP1 | 1.00 | 1.00 | 1.00 |
| PZXPP2 | 1.00 | 1.00 | 1.00 |
| PZXPP3 | 1.00 | 1.00 | 1.00 |
| PZXPP4 | 1.00 | 1.00 | 1.00 |
| PZXPP5 | 1.00 | 0.80 | 0.89 |
| PZXPP6 | 1.00 | 1.00 | 1.00 |
| PZXPP7 | 1.00 | 1.00 | 1.00 |
| PZXPP8 | 1.00 | 1.00 | 1.00 |
| PZXIPP1 | 1.00 | 1.00 | 1.00 |

| Collection point | Prec. | Rec. | F1 |
|---|---|---|---|
| PZIVPP7 | 1.00 | 1.00 | 1.00 |
| <u>PZIVPP8</u> | <u>1.00</u> | <u>0.43</u> | <u>0.60</u> |
| PZVPP1 | 1.00 | 1.00 | 1.00 |
| <u>PZVPP2</u> | <u>1.00</u> | <u>0.80</u> | <u>0.89</u> |
| PZVPP3 | 1.00 | 1.00 | 1.00 |
| PZVPP4 | 1.00 | 1.00 | 1.00 |
| PZVPP5 | 1.00 | 1.00 | 1.00 |
| <u>PZVIPP1</u> | <u>0.75</u> | <u>1.00</u> | <u>0.86</u> |
| PZVIPP2 | 1.00 | 1.00 | 1.00 |
| PZVIPP3 | 1.00 | 1.00 | 1.00 |
| PZVIPP4 | 1.00 | 1.00 | 1.00 |
| PZVIPP5 | 1.00 | 1.00 | 1.00 |
| PZVIPP6 | 1.00 | 1.00 | 1.00 |
| PZVIPP7 | 1.00 | 1.00 | 1.00 |
| PZVIPP8 | 1.00 | 1.00 | 1.00 |

| Collection point | Prec. | Rec. | F1 |
|---|---|---|---|
| PZXIPP2 | 1.00 | 1.00 | 1.00 |
| PZXIPP3 | 1.00 | 1.00 | 1.00 |
| PZXIPP4 | 1.00 | 1.00 | 1.00 |
| <u>PZXIPP5</u> | <u>0.75</u> | <u>0.75</u> | <u>0.75</u> |
| <u>PZXIIPP1</u> | <u>0.67</u> | <u>1.00</u> | <u>0.80</u> |
| PZXIIPP2 | 1.00 | 1.00 | 1.00 |
| PZXIIPP3 | 1.00 | 1.00 | 1.00 |
| PZXIIPP4 | 1.00 | 1.00 | 1.00 |
| PZXIIPP5 | 1.00 | 1.00 | 1.00 |
| <u>PZXIIPP6</u> | <u>0.75</u> | <u>0.75</u> | <u>0.75</u> |
| PZXIIPP7 | 1.00 | 1.00 | 1.00 |
| ***Micro average*** | *0.94* | *0.94* | *0.94* |
| ***Macro average*** | *0.94* | *0.94* | *0.93* |
| ***Weighted average*** | *0.96* | *0.94* | *0.94* |
| ***Sample average*** | *0.94* | *0.94* | *0.94* |

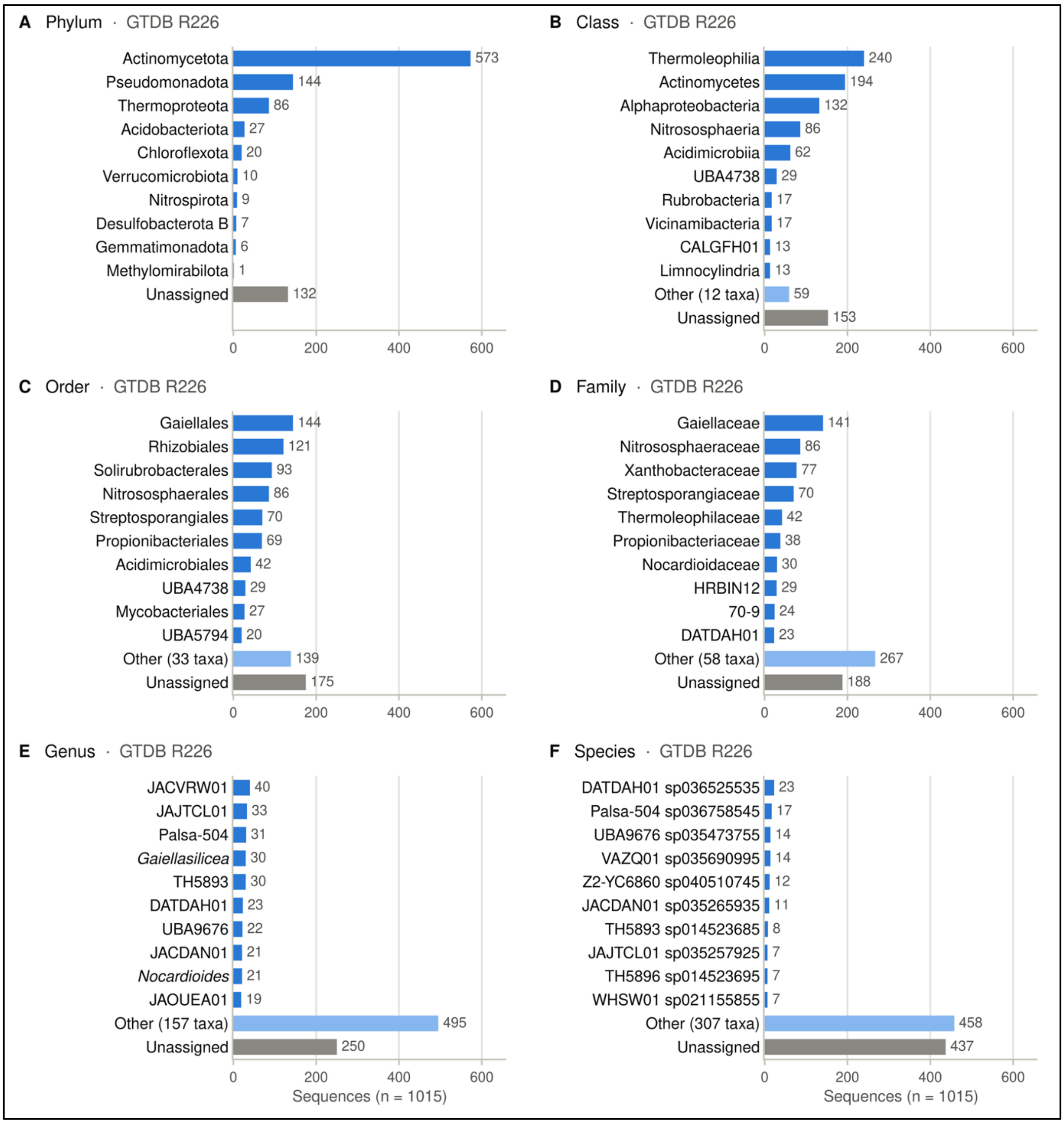


**Supplementary Figure S1.** Taxonomic composition of the 1015 classification features at each rank, classified against the Genome Taxonomy Database, release 226 (GTDB R226). (A) Phylum, (B) class, (C) order, (D) family, (E) genus and (F) species. Each panel shows the ten most frequent taxa at that rank with the number of features assigned to each. Less frequent taxa are pooled as “Other”, with the number of pooled taxa in brackets; all ten phyla are shown in (A). “Unassigned” counts the features with no label at that rank, which were labelled only at a higher rank or not classified at all. Taxa with equal counts are ordered alphabetically. Latin genus names are in italics, and alphanumeric names are GTDB placeholders. Genus- and species-rank labels denote the nearest GTDB relative, not an identification. The complete list of taxa at every rank is given in Supplementary Table S2.

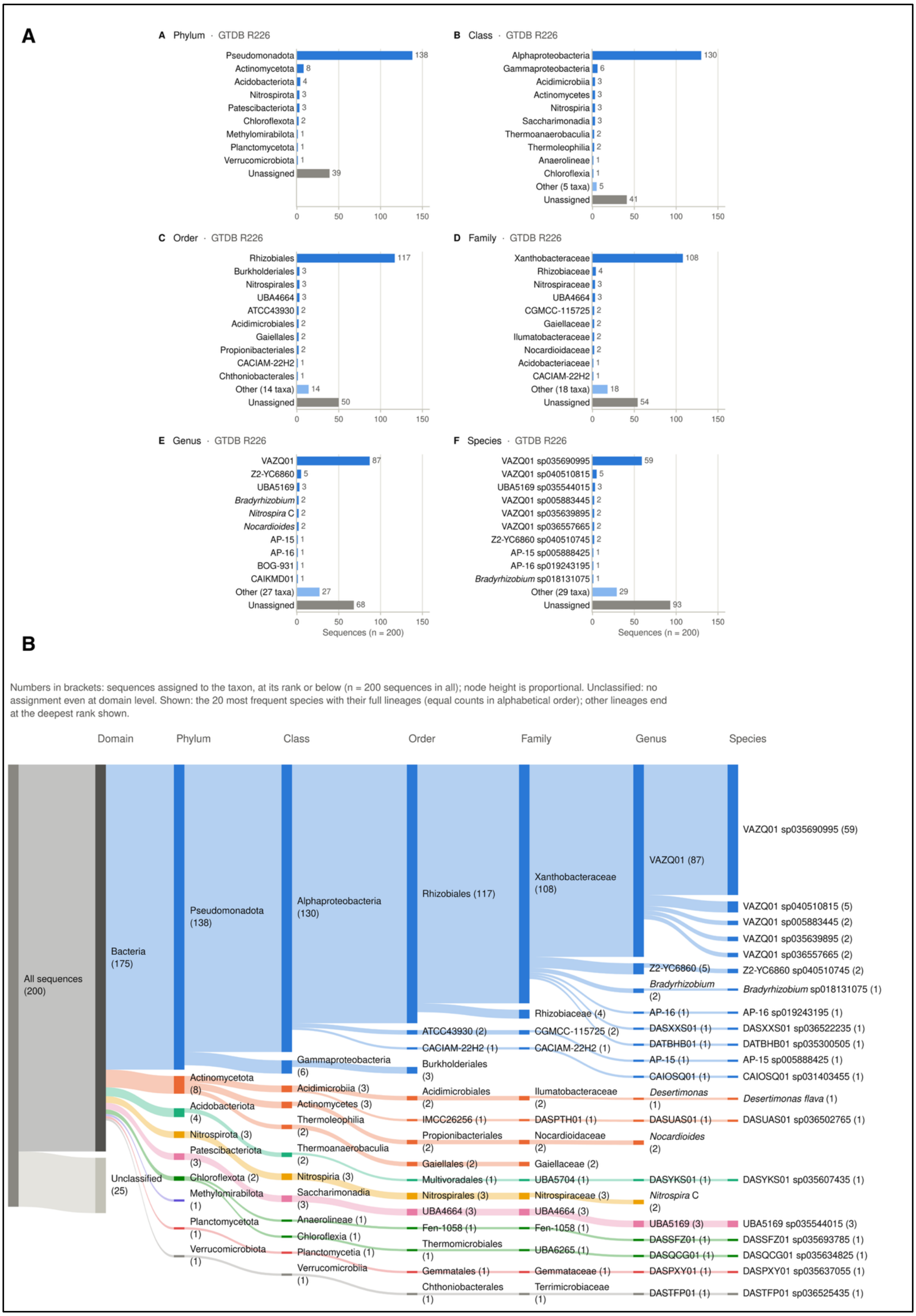


**Supplementary Figure S2.** Taxonomic placement of the 200 sequences of the technology testing panel *(Marszałek et al., 2026)* against the Genome Taxonomy Database, release 226 (GTDB R226). (A) Share of sequences assigned at each rank, from domain to species. A sequence counts as assigned at a rank when its label lies at that rank or below; unassigned sequences were labelled only at a higher rank or not classified at all. Values are numbers of sequences and percentages of all 200. (B) Lineages of the sequences from domain to species. Numbers in brackets give the sequences assigned to a taxon at its rank or below, node height is proportional to that number, and colour denotes phylum. The 20 most frequent species-rank labels are shown with their full lineages, with equal counts ordered alphabetically; other lineages end at the deepest rank shown. Unclassified sequences had no assignment at domain level. Latin genus names are in italics, and alphanumeric names are GTDB placeholders. Genus- and species-rank labels denote the nearest GTDB relative, not an identification. The complete list of taxa and the per-sequence assignments are given in Supplementary Table S4.

**Supplementary Table S2. [CSV]** Classification panel: every taxon at every rank, with counts, percentages, lineage and a Latin/placeholder column.

**Supplementary Table S3. [CSV]** Classification panel: one row per feature with label, rank, lineage, open-reading-frame support, top hit, E-value, bit score and weak-evidence flag.

**Supplementary Table S4. [CSV]** Technology testing panel: the same two tables, as two sheets.
